# Structural Basis of *Alu* RNA Recognition by Ku70/80 and DNA-PK

**DOI:** 10.64898/2026.12.22.775997

**Authors:** Angela Jorgic, Chloe Hall, Himani Amin, Steven W. Hardwick, Kefei Yu, Li Han, Jens Schmidt, Katheryn Meek, Amanda K. Chaplin

**Author notes:** **Joint corresponding authors, Lead author email and contact:** Amanda K. Chaplin.

## Abstract

The Ku70/80 heterodimer is known to initiate the DNA-double strand break repair process non-homologous end joining (NHEJ) through its canonical role as a DNA end recognition factor. However, several non-canonical functions have been attributed to Ku70/80, including recently a role in suppression of aberrant splicing associated with primate-specific *Alu* RNA elements. How this canonical DNA-binding complex recognises structured RNA, and whether RNA bound Ku70/80 can mediate formation of DNA-PK remains unknown. Here, we define the structural basis of human Ku70/80 recognition of the SNHG32 antisense *Alu* stem-loop 1 (asSL1) RNA using cryo-electron microscopy, biochemical and functional analysis. Ku70/80 directly binds and encircles asSL1 RNA through its canonical nucleic-acid-binding channel, but local RNA recognition differs markedly from DNA. Ku80 Arg^271^ adopts a distinct conformation within the RNA duplex, accompanied by extrusion of an unpaired nucleotide from the RNA stem. Additional interactions position the RNA hairpin adjacent to the Ku70 N-terminus and the Ku80 C-terminal region before the C-terminal domain, revealing an extended RNA-recognition interface. We further determine the architecture of an RNA-bound DNA-PK complex and show that RNA supports DNA-PKcs recruitment. RNA engagement also stabilises additional kinase-proximal density, indicating a DNA-PKcs regulatory state distinct from canonical DNA-bound DNA-PK. Together, these structures reveal a specialised mechanism by which Ku70/80 recognises structured antisense *Alu* RNA and demonstrate that RNA can remodel the architecture of DNA-PK, providing a molecular overview for emerging primate specific functions of canonical DNA-repair factors in mRNA splicing.

## Introduction

*Alu* elements are primate-specific short interspersed nuclear elements derived from 7SL RNA that comprise approximately 10 % of the human genome, with more than one million copies. Most reside within introns, where inverted *Alu* sequences can form structured double-stranded RNA and introduce potential cryptic splice sites ^1,2^.

The Ku70/80 heterodimer is a DNA recognition factor central to the initiation of the DNA repair pathway non-homologous end joining (NHEJ), where it recognises and encircles exposed DNA ends, recruiting DNA-PKcs and downstream processing and ligation factors. However, increasing evidence points to functions beyond canonical NHEJ, including telomere maintenance, replication-fork stability, innate immune signalling and RNA regulation ^3,4^. Of particular interest, loss of Ku is not tolerated in human cells, which is distinct from mouse cells that are viable though often exhibiting fitness deficits beyond their obvious extreme radiosensitivity. These findings raise the possibility that Ku has acquired primate-specific functions beyond DNA repair. Recent studies implicate Ku in regulating robust alternative mRNA splicing facilitated by intronic *Alu* elements, yet the molecular basis of Ku’s interaction with RNA remains unknown ^5^.

Ku depletion promotes the use of cryptic splice acceptors associated with antisense *Alu* elements, supporting a role for Ku in suppressing aberrant *Alu*-derived ^5^. Ku has also been reported to recognise RNA stem-loops within antisense *Alu* sequences ^6^. Together, these observations raise the possibility that Ku directly recognises structured *Alu* RNA to regulate splice-site accessibility.

How Ku recognises RNA, however, remains unclear. It is unknown whether RNA occupies the canonical Ku nucleic-acid-binding channel, which molecular features distinguish RNA from DNA recognition, or how RNA binding influences assembly and regulation of DNA-PK.

Here, we define the structural basis of RNA recognition by human Ku70/80 and DNA-PK using cryo-electron microscopy (cryo-EM), RNA binding experiments and structure-guided functional analysis. For these studies we synthesized an Alu element present in intron 2 of the SNHG32 [Small Nucleolar RNA Host Gene 32] transcript a highly differentially spliced SNORD transcript that is impacted by loss of Ku or DNA-PKcs that is expressed in many cell lines. Structures of the SNHG32 antisense *Alu* stem-loop 1 (asSL1) bound to Ku70/80 reveal a mode of RNA recognition distinct from canonical DNA binding. We identify Ku80 Arg^271^ as a key component of the RNA-binding interface and reveal an additional interaction between the Ku70 N-terminal region and the RNA hairpin. We further determine the architecture of RNA-bound DNA-PK, revealing altered positioning of Ku70/80 relative to DNA-PKcs, and identify additional density at the kinase site not seen with DNA. Together, these structures reveal how canonical DNA-repair machinery recognises structured RNA and provide a molecular overview for understanding the emerging role of Ku70/80 and DNA-PK in *Alu*-associated RNA processing.

## Results

### Ku70/80 directly binds and encircles SNHG32 asSL1 RNA

To determine whether Ku70/80 directly binds structured RNA, we performed electrophoretic mobility shift assays (EMSAs) using Cy5-labelled SNHG32 asSL1 RNA, with purified human Ku70/80 **(Figure S1)**. RNA was maintained at 2 nM and Ku70/80 titrated from 2–500 nM **(Figure 1A)**. A clear mobility shift was observed at the lowest Ku70/80 concentration tested (2 nM; 1:1 Ku70/80:RNA), demonstrating direct binding to asSL1 RNA with a high affinity. Increasing Ku70/80 concentrations generated additional slower-migrating species, with an upper species becoming predominant at approximately 16 nM Ku70/80, consistent with formation of stable higher-order Ku70/80–RNA assemblies.

**Figure 1:**
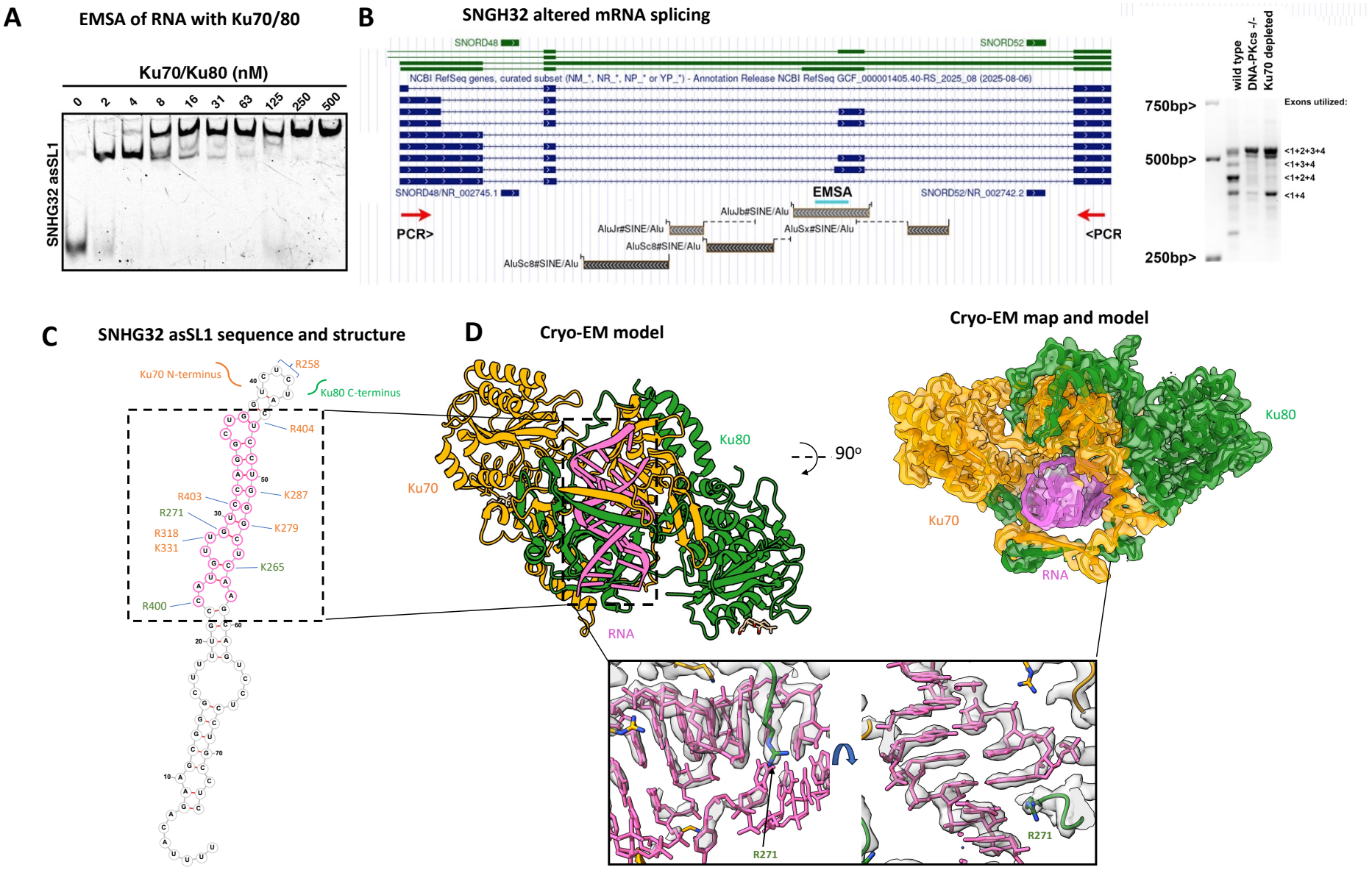
Cryo-EM structure of Ku bound to SNHG32 asSL1 RNA. **A)** EMSA showing increasing concentrations of Ku (nM) with 2 nM RNA containing a Cy5 label for imaging. **B)** Cellular depletion of DNA-PKcs or Ku results in altered mRNA splicing. UCSC Genome Browser depiction of the intron/exon structure of SNGH32 (Small Nucleolar RNA Host Gene 32) and numerous possible alternative transcripts that are possible both from differential exon usage, but also alternative 5’ and 3’ splice sites. In addition, two snoRNAs are encoded within introns of SNGH32. RT-PCR was performed on cDNA prepared from wild type 293T cells, or 293T cells that were depleted of DNA-PKcs by Crispr deletion or depleted of Ku70 by introducing a halo-tag to the N-termini of both alleles and treating cells with protac to induce degradation of Halo-Ku70. Splice variants are altered both by differential exon use and differential 5’ or 3’ splice site use. **C)** Schematic of the SNHG32 asSL1 RNA used in the experiments. Residues from Ku70 (orange) and Ku80 (green) are shown in their interacting position. **D)** Model 90° rotated from B showing the RNA threading through the central nucleic acid binding domain. Inset, showing Arg^271^ position relative to the RNA. Ku70 in orange, Ku80 in green and RNA

In **Figure 1B**, the genomic intron/exon structure of SNGH32 (Small Nucleolar RNA Host Gene 32, from the UCSC Genome Browser) is depicted; our previous study showed a number of alternative splice variants that were sensitive to Ku depletion that involve the first four exons of SNGH32 (depicted in **Figure 1**) ^5^. Recently, we have determined that the Halo flag introduced at the N-terminus of DNA-PKcs has a strong impact on alternative splicing; our ongoing work has established that like Ku, DNA-PKcs depletion also impacts alternative splicing, but to a lesser extent than depletion of Ku (data not shown).

The SNGH32 transcript is impacted by loss of either DNA-PKcs or Ku. As can be seen from the transcript annotation, there are not only numerous possible alternative transcripts that result from alternative exon inclusion there are also alternative 5’ and 3’ splice sites. In addition, two snoRNAs are encoded within introns of SNGH32. RT-PCR was performed on cDNA prepared from wild type 293T cells, or 293T cells that were depleted of DNA-PKcs by Crispr deletion or depleted of Ku70 by introducing a halo-tag to the N-termini of both alleles and treating cells with protac to induce degradation of Halo-Ku70. Splice variants are altered both by differential exon use and differential 5’ or 3’ splice site use.

Having established direct RNA binding to Ku, we next asked whether asSL1 RNA could support assembly of DNA-PK. Guided by the EMSA and our established conditions for reconstituting DNA-PK with Ku70/80, asSL1 RNA and purified DNA-PKcs **(Figure S2)** were assembled at a 4:1:0.5 molar ratio and vitrified for cryo-EM analysis. Well-defined DNA-PK-like particles were readily observed in the resulting micrographs **(Figure S3)**.

Cryo-EM data collection and processing in CryoSPARC yielded a 2.93 Å reconstruction of Ku70/80 bound to SNHG32 asSL1 RNA **(Figure 1D, S4-S5)**. The structure reveals that Ku70/80 encircles the RNA within its central nucleic-acid-binding channel, broadly resembling the architecture of DNA-bound Ku70/80. Continuous RNA density traverses the Ku70/80 channel, demonstrating that structured RNA can engage the canonical Ku70/80 nucleic-acid-binding region.

### Ku70/80 binds to the SNHG32 asSL1 RNA bulge

Despite the length of the RNA substrate used for complex assembly, only the region directly associated with Ku70/80 was sufficiently well resolved for confident atomic modelling **(Figure 1C, D)**. Density corresponding to the RNA extending from either side of the Ku70/80 channel was weaker and less well defined, consistent with increased conformational flexibility outside the protein-bound region. We therefore restricted atomic interpretation to the well-resolved RNA segment within the Ku70/80 interface.

Within this region, the 2.93 Å map resolves specific protein–RNA contacts, enabling us to define how Ku70/80 accommodates the SNHG32 asSL1 RNA within a channel previously characterised primarily for DNA recognition **(Figure 1C, S7)**. Through careful modelling of the RNA within this region, we could assign the ability of Ku70/80 to bind clearly to the central bulge within the SNHG32 asSL1 RNA substrate. Although the overall architecture resembles DNA-bound Ku70/80, closer examination reveals distinct local interactions at the RNA interface, indicating that Ku70/80 recognises RNA through a specialised mode of nucleic-acid engagement. Interestingly, the resolution was sufficient that we also modelled three CHAPSO molecules (used for preventing preferred orientation in the cryo-EM grids.)

### Ku80 Arg^271^ adopts a distinct conformation during RNA recognition

Closer examination of the Ku70/80–RNA interface revealed a striking rearrangement centred on Ku80 Arg^271^ **(Figure 1C, 2, S7)**. In the RNA-bound structure, the Arg^271^ side chain projects into the groove of the double-stranded region of asSL1 RNA. By contrast, comparison with the DNA-bound Ku structure (PDB: 9GYG a Ku-PAXX-DNA structure – due to being high-resolution ^7^) shows Arg^271^ adopting an inward-facing conformation, away from the equivalent nucleic-acid groove **(Figure 2C)**.

**Figure 2:**
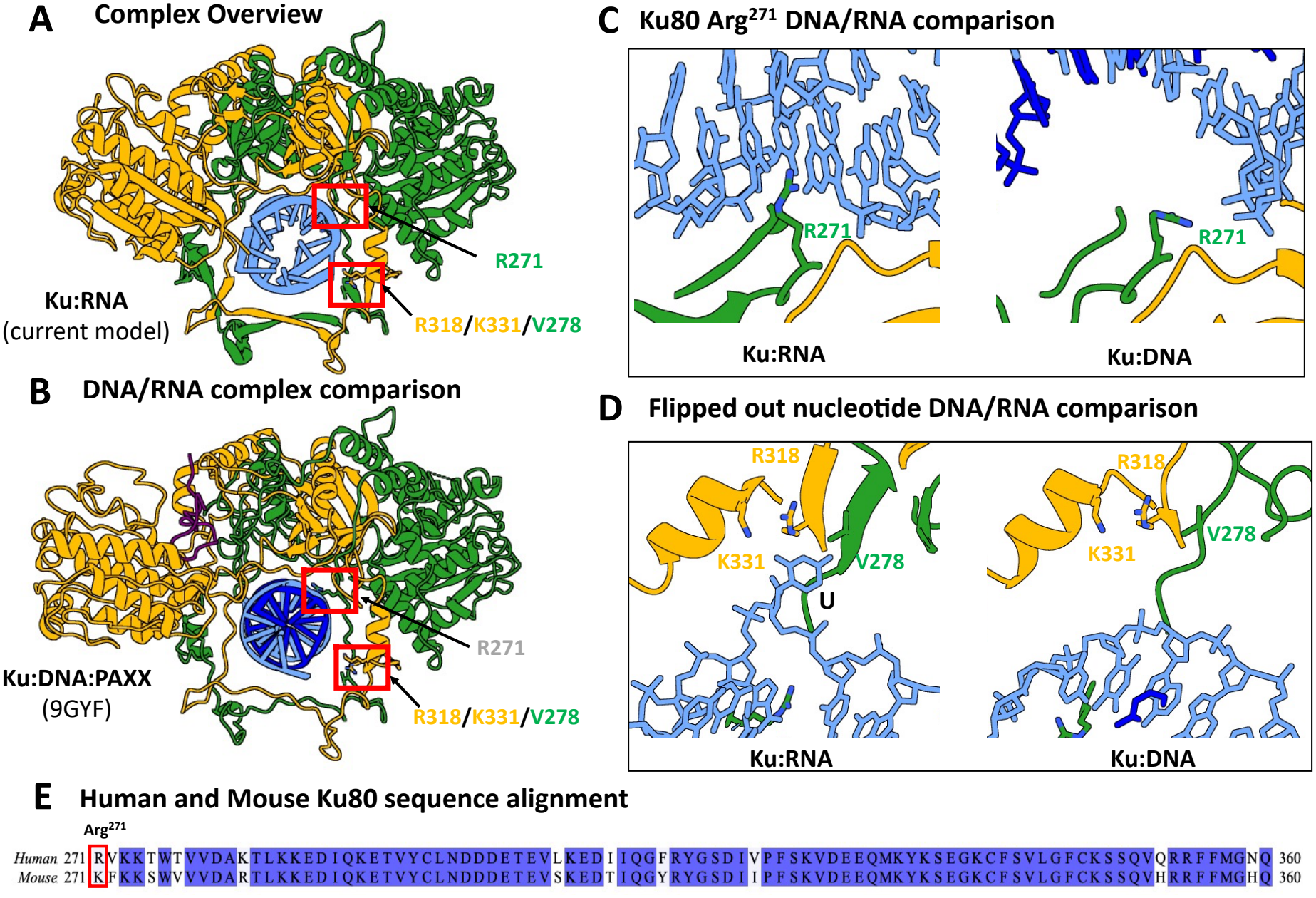
Ku-RNA comparison with Ku-DNA. **A)** Ku-RNA complex overview from this study, with the position of Arg^271^ and Arg^318^, Lys^331^ and Val^278^. Ku70 in orange, Ku80 in green and RNA in light blue. **B)** Overlay of Ku-RNA with Ku-DNA-PAXX (PDB: 9GYF – due to high resolution^7^). Positions of key residues in A are also shown and colours the same except DNA in dark blue and the PAXX peptide dark purple. **C)** Close-up view of Arg^271^ in the RNA and DNA structures, showing interaction with RNA and flipped away in the DNA complex. **D)** Close-up view of the flipped-out Uracil nucleotide in the RNA structure compared to the DNA complex. Arg^318^, Lys^331^ and Val^278^ residues are labelled. RNA is shown in light blue, DNA dark blue, Ku70 in orange and Ku80 in green. **E)** Multiple sequence alignment of human and mouse Ku80 showing on residues 271 to 260 (full alignment in **Figure S8**, Residue 271 is shown with a red box to highlight the difference between human and mouse.

The altered conformation of Arg^271^ is accompanied by a local rearrangement of the RNA itself. Arg^271^ sits within the final double-stranded base-paired RNA region. Following this, most notably, a uracil nucleotide is displaced from the base-paired RNA stem and adopts a flipped-out conformation directed towards the Ku80 surface, adjacent to Val^278^. The surrounding interface also contains Arg^318^ and Lys^331^ of Ku70, placing the extruded nucleotide within a distinct Ku70/80 interaction environment that is absent from the equivalent DNA-bound complex **(Figure 2D)**.

Thus, although RNA and DNA both occupy the central Ku70/80 nucleic-acid-binding channel, their local modes of recognition differ substantially. RNA binding is associated with repositioning of Arg^271^ and extrusion of an RNA nucleotide from the duplex, revealing a previously unrecognised mode of nucleic-acid recognition by Ku70/80.

### Ku80 Arg^271^ is a candidate determinant of species-specific RNA recognition

These observations identify Ku80 Arg^271^ as a candidate determinant of RNA-specific recognition. Interestingly, sequence comparison reveals that this position differs between species: human Ku80 contains an arginine at position 271, whereas the corresponding residue in mouse Ku80 is lysine **(Figure 2E, S8)**. Although both residues are positively charged, the distinct side-chain chemistry and geometry could influence recognition of the structured RNA interface identified here.

This substitution is particularly intriguing given the emerging evidence that Ku70/80 performs primate-specific functions in RNA processing and that Ku70/80 loss is cell lethal in human cells but not in mouse cells. Our structure therefore raises the possibility that evolutionary variation at this interface contributes to differences in Ku-mediated RNA recognition between species.

### The Ku70 N-terminal region approaches the RNA hairpin

Although RNA density extending from either side of the Ku70/80 channel was insufficiently resolved for confident atomic modelling, inspection of the cryo-EM map at higher contour levels revealed additional density connecting the RNA hairpin to the N-terminal region of Ku70 **(Figure 3)**. This density places the Ku70 N-terminus in close proximity to the terminal stem-loop of asSL1 RNA, with Ku70 Arg^258^ positioned at the putative protein–RNA interface.

**Figure 3:**
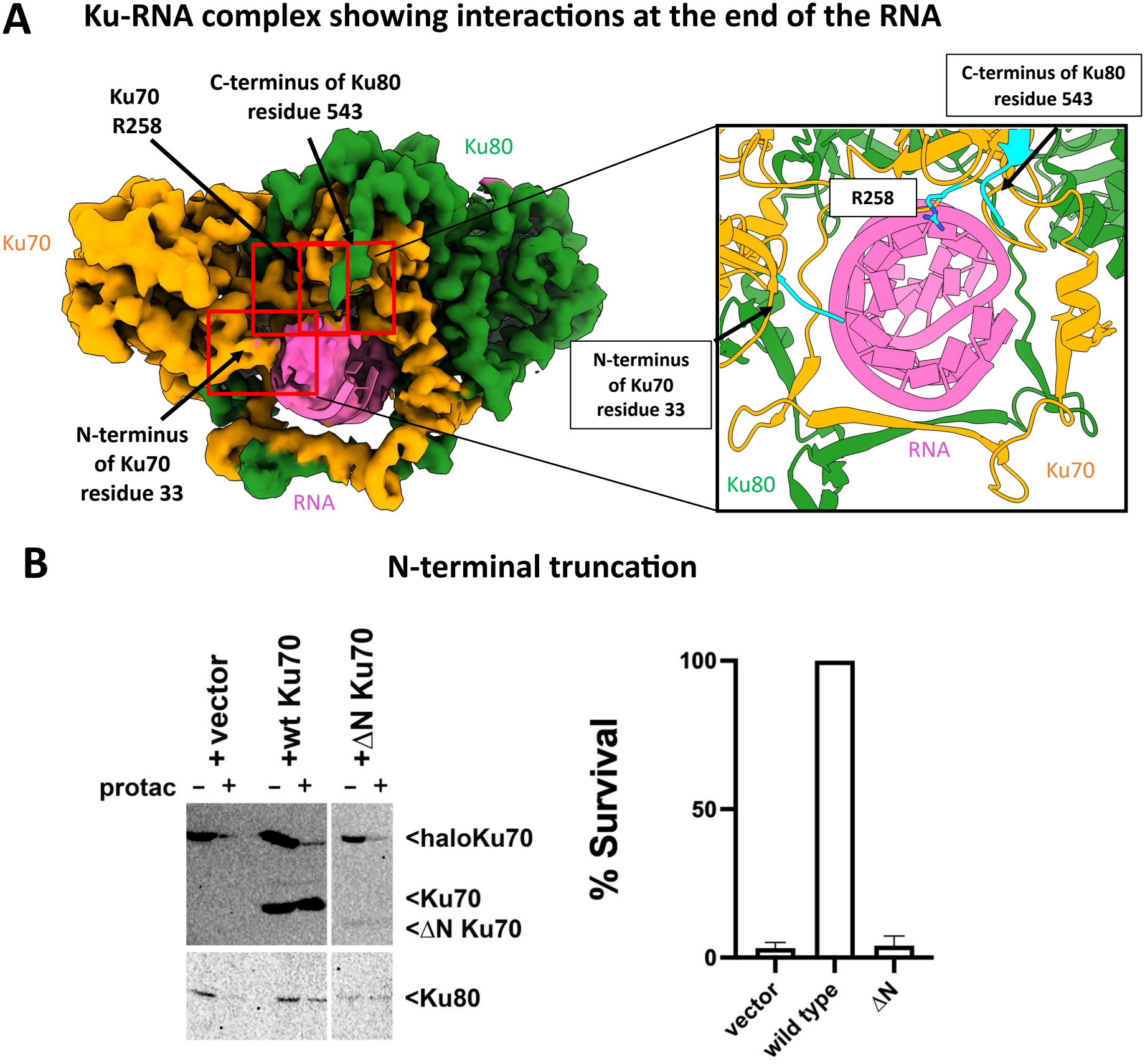
Interactions with the end of the RNA. **A)** Cryo-EM map and higher contour level and model showing interactions between the N-terminus of Ku70 from residue 33, C-terminal region around residue 543 of Ku80 and Ku70 Arg^258^ region with the last RNA hairpin. Inset, shows a close-up view of these interactions. Ku70 is in orange, Ku80 in green and RNA in pink. **B)** N-terminally deleted Ku70 cannot rescue cell survival ablated for halo-Ku70 expression. Western blots probing for Ku70 and Ku80 of Halo-Ku70 293T cells treated with 1 μM Halo-PROTAC. B. Rescue experiments for Halo-Ku70 expressing 293T cells treated with 1 μM Halo-PROTAC for 96 hours, complemented by stable transfection of vector only, human Ku70, or ΔN Ku70. Cell survival was assessed by MTT staining and compared to blasticidin resistance conferred by the expression plasmids (N=3 biological replicates, Mean±SEM). Whereas both wild type and ΔN human Ku70 stabilize Ku80 when HFKu70 is depleted, only wild type Ku70 rescues cell viability.

Therefore, to test this, Halo-Ku70 293T cells were stably transfected with vector only, wild type Ku70 or Ku70 harboring a 62-residue N-terminal deletion (ΔN). This Ku70 mutant has previously been shown to stabilize Ku80 expression but does not complement the NHEJ deficits of Ku70 deficient cells ^8,9^. As can be seen, whereas both wild type and ΔN Ku70 stabilize Ku80 expression when Halo-Ku70 is depleted from cells by treatment with protac, cells expressing the ΔN mutant are similarly sensitive to Halo-Ku70 depletion as cells transfected with vector alone.

Interestingly, the corresponding end of the RNA also lies close to the C-terminal region of Ku80. This region precedes the C-terminal globular domain and the distal Ku80 C-terminal helix, which participates in higher-order DNA-PK Ku80-mediated dimeric assembly. Thus, the structured RNA appears to be positioned at an interface where both Ku70 and Ku80 terminal regions converge.

These observations suggest that RNA recognition by Ku70/80 extends beyond engagement of the central nucleic-acid-binding channel. The proximity of the Ku70 N-terminal and Ku80 C-terminal regions to the RNA hairpin raises the possibility that structured RNA induces or stabilises a distinct Ku70/80 conformation. Such rearrangements could potentially influence subsequent recruitment or organisation of DNA-PKcs, providing a mechanism by which RNA-bound Ku70/80 may generate a molecular state distinct from canonical DNA-bound Ku70/80.

### RNA binding induces a distinct DNA-PK architecture

Further classification and refinement yielded a cryo-EM reconstruction of the complete Ku70/80–SNHG32 asSL1 RNA–DNA-PKcs complex at an overall resolution of 3.65 Å **(Figure 4A, S6)**. DNA-PKcs from the previously determined DNA-bound DNA-PK structure (PDB: 6ZHA ^10^) could be readily accommodated within the reconstruction. While the Ku70/80–RNA structure determined above fitted the density well overall, the Ku70 vWA domain adopts a more open conformation in the DNA-PKcs-bound complex, positioning the domain against DNA-PKcs. This opening of Ku70 vWA domain is similarly seen with DNA binding to DNA-PK. Although, the overall DNA-PK structure bound to RNA looks similar to the DNA bound structure, several notable structural differences could be observed.

**Figure 4:**
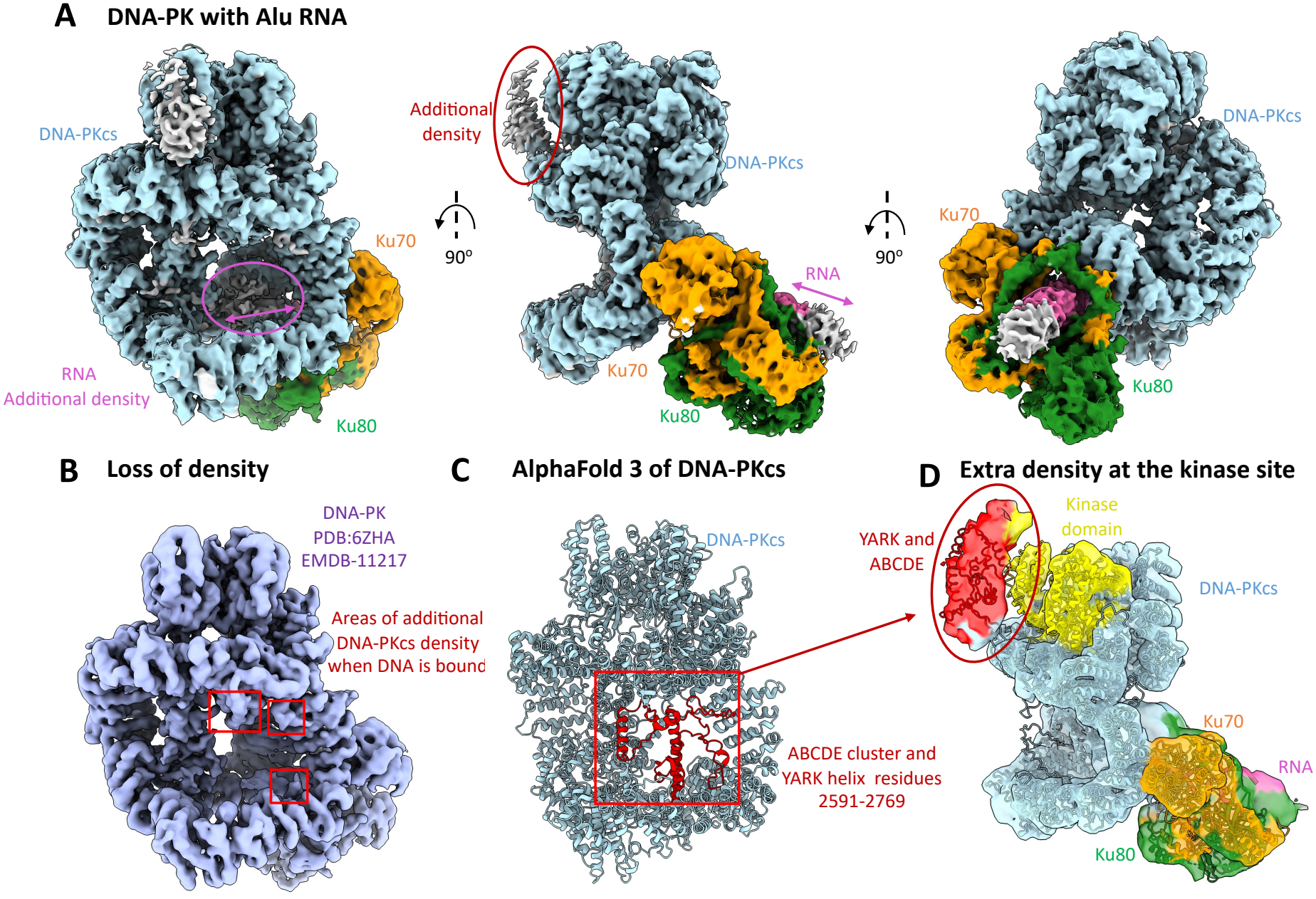
Cryo-EM structure of DNA-PK bound to SNHG32 asSL1 RNA. **A)** Three views of the overall map to 3.65 Å resolution and model of DNA-PK bound to RNA. DNA-PKcs is in light blue, Ku70 in orange, Ku80 in green, RNA in pink. Additional density for the RNA is shown in grey and labelled and additional density at the kinase region is circled in red. **B)** DNA-PK with DNA cryo-EM map EMDB-11217, shown in purple. Red squares show areas of extra density in the DNA map compared to the RNA map. **C)** AlphaFold 3 prediction of DNA-PKcs (light blue), showing the central DEB (YARK) helix and ABCDE region in red. **D)** The DEB YARK helix and ABCDE phosphorylation region (red) roughly docked into the additional density at the kinase site (yellow). DNA-PKcs is in light blue, Ku70 orange, Ku80 green and RNA pink.

First, RNA density extends beyond the region resolved in the isolated Ku70/80–RNA structure and continues further towards the DNA-PKcs nucleic-acid-binding cradle **(Figure 4A)**. This was unexpected because only a few nucleotides were not modelled on the end of the RNA within Ku70/80. Therefore, the RNA has threaded further through Ku70/80 and DNA-PKcs once the DNA-PK holoenzyme complex is formed.

Second, the relative positioning of Ku70/80 and DNA-PKcs also differs from canonical DNA-bound DNA-PK. In the RNA-bound complex, Ku70/80 is displaced further from DNA-PKcs, producing a more extended architecture than that observed with DNA **(Figure S9)**. This suggests that although structured RNA can promote DNA-PK assembly, the protein complex accommodates RNA through a distinct molecular geometry.

A further striking feature is the presence of additional density adjacent to the DNA-PKcs kinase region that is absent from canonical DNA-bound DNA-PK structures. This density is smaller than the additional Ku70/80 density previously observed in nucleosome-associated DNA-PK assemblies and cannot be attributed to a second Ku70/80 heterodimer ^11^. Concomitantly, density within the central DNA-binding cradle is reduced relative to DNA-bound DNA-PK **(Figure 4B, D)**.

The DNA-PKcs DNA-end-binding region includes the DNA-end-blocking (DEB) helix, including YARK residues, previously shown to be important in sensing DNA and efficient DNA-repair ^12^. This region is also flexibly linked to the ABCDE phosphorylation site of DNA-PKcs **(Figure 4C)**

We therefore considered whether the altered density observed in the RNA-bound complex could represent a rearranged DNA-PKcs regulatory element. Rigid-body repositioning of residues 2577-2784 places this region within the kinase-proximal density following an approximately 180° reorientation **(Figure 4C, D)**. At the current resolution, however, the density is insufficient to assign this region unambiguously. We therefore interpret this observation as evidence that RNA stabilises a DNA-PKcs conformation distinct from canonical DNA-bound DNA-PK, which could indicate DNA-PK autophosphorylation in cis.

Together, these data show that structured asSL1 RNA supports assembly of the complete DNA-PK complex but induces substantial changes in its architecture: Ku70/80 is repositioned relative to DNA-PKcs, a greater extent of the RNA engages the DNA-PKcs cradle, and an additional kinase-proximal density emerges. These observations suggest that RNA does not simply substitute for DNA within a canonical DNA-PK complex, but instead promotes a distinct RNA-bound state of DNA-PK.

## Discussion

Our findings reveal cryo-EM structures of RNA bound to Ku and DNA-PK. Through structural analysis, we reveal a previously uncharacterised mode of RNA recognition by the canonical DNA-repair machinery. Although Ku70/80 encircles *Alu*-derived RNA through the same central channel used for DNA-end recognition, the molecular interactions differ substantially. In particular, the repositioning of Ku80 Arg^271^ and the extrusion of a uracil nucleotide from the RNA stem reveals a distinct recognition interface that accommodates the structural features of double-stranded RNA. Together with the proximity of the Ku70 N-terminal and Ku80 C-terminal regions to the RNA hairpin, these observations suggest that RNA recognition involves interactions extending beyond the canonical nucleic-acid-binding channel.

These structural findings provide further understanding of the emerging role of Ku in regulating *Alu*-associated RNA processing. Previous studies have implicated Ku in suppressing aberrant splice-site usage associated with antisense *Alu* elements, although how Ku recognises these RNA structures has remained unclear. Our results suggest that local RNA architecture may contribute to recognition by Ku, potentially enabling discrimination between different nucleic acid substrates. Interestingly, the RNA-interacting residue Ku80 Arg^271^ is replaced by lysine in mouse Ku80. Although the functional significance of this substitution remains to be established, it raises the possibility that evolutionary variation within the Ku nucleic-acid-binding interface contributes to differences in RNA recognition between species. Whether these interactions influence splice-site accessibility or the recruitment of additional RNA-processing factors remains an important question.

Beyond RNA recognition by Ku, our structures demonstrate that RNA can support assembly of the complete DNA-PK complex. Although the overall architecture resembles DNA-bound DNA-PK, RNA engagement is associated with altered positioning of Ku70/80 relative to DNA-PKcs and additional density adjacent to the kinase region. These differences suggest that RNA can stabilise a distinct conformational state of DNA-PK. The identity of the kinase-proximal density remains unresolved, precluding a definitive assignment to a particular regulatory element or phosphorylation-associated rearrangement. Nevertheless, its appearance raises the possibility that RNA binding influences the organisation of regulatory regions within DNA-PKcs, with potential implications for kinase-dependent functions beyond DNA repair.

Together, our findings extend the molecular repertoire of Ku70/80 and DNA-PK beyond their established roles in DNA double-strand break repair. By revealing how structured *Alu* RNA engages Ku and supports a distinct DNA-PK assembly, these structures provide a foundation for investigating how canonical DNA-repair factors participate in RNA processing and whether RNA-dependent conformational changes contribute to their functional diversification.

## Methods

### Ku70/80 expression and purification

Full-length His-tagged human Ku70/80 was expressed in Sf9 insect cells using a pFastBac Dual construct provided by the Jean-Baptiste Charbonnier laboratory (I2BC, CEA Paris-Saclay), according to Chaplin *et al* ^10,12^. Cell pellets were resuspended in lysis buffer containing 20 mM Tris-HCl pH 8.0, 850 mM NaCl, 150 mM KCl, 40 mM imidazole, 10 mM β-mercaptoethanol (BME), and protease inhibitors. Cells were lysed by sonication on ice (50% amplitude; 5 s on/25 s off for a total sonication time of 3 min). Benzonase (3 μL) and MgCl_2_ (10 mM) were added and the lysate incubated for 20 min at 4°C with stirring before clarification by centrifugation at 18,000 × g for 40 min at 4°C.

The clarified lysate was incubated with pre-equilibrated Ni-NTA resin for 1 h at 4°C. Resin was washed with lysis buffer and Ku70/80 eluted in 20 mM Tris-HCl pH 8.0, 150 mM NaCl, 300 mM imidazole, and 10 mM BME. Ku70/80-containing fractions were pooled and dialysed overnight at 4°C against 20 mM Tris-HCl pH 8.0, 50 mM NaCl, 50 mM KCl, and 10 mM BME.

The dialysed sample was further purified by anion-exchange chromatography using a Q column. Bound protein was eluted using increasing ionic strength with buffer containing 20 mM Tris-HCl pH 8.0, 850 mM NaCl, 150 mM KCl, and 10 mM BME. Ku70/80-containing fractions were pooled, supplemented with 5% (v/v) glycerol, aliquoted and stored at −80°C until use.

### DNA-PKcs purification

Endogenous DNA-PKcs was purified from HeLa nuclear extract (IpraTECH) according to Chaplin *et al* ^10,12^. Nuclear extract pellets were resuspended in 20 mM HEPES pH 7.6, 100 mM NaCl, 10% (v/v) glycerol, 2 mM MgCl_2_, 5 mM DTT, and 0.2 mM PMSF and dialysed overnight against the same buffer at 4°C. Insoluble material was removed by centrifugation at 18,000 × g for 30 min at 4°C, and the supernatant filtered through a 0.22-μm filter.

DNA-PKcs was purified sequentially by anion-exchange, heparin-affinity, cation-exchange and final anion-exchange chromatography using an ÄKTA Pure system. First, the extract was applied to HiTrap Q HP columns equilibrated in 20 mM HEPES pH 7.6, 100 mM NaCl, 10% glycerol, 2 mM MgCl_2_, and 5 mM DTT, and proteins were eluted using a NaCl gradient to 1 M NaCl. DNA-PKcs-containing fractions were pooled and applied to HiTrap Heparin columns, followed by Mono S 5/50 GL and Mono Q 5/50 GL chromatography, using NaCl gradients for elution at each step.

Fractions containing DNA-PKcs were identified by SDS-PAGE, pooled and concentrated using a 10-kDa MWCO centrifugal concentrator. Purified DNA-PKcs was exchanged into cryo-EM buffer containing 20 mM HEPES, 200 mM NaCl, 0.5 mM EDTA, 2 mM MgCl_2_ and 5 mM DTT, pH 7.6 before complex assembly.

### Electrophoretic mobility shift assays (EMSAs)

Binding of Ku70/80 to SNHG32 antisense *Alu* stem-loop 1 (asSL1) RNA was assessed by electrophoretic mobility shift assay (EMSA). Cy5-labelled asSL1 RNA was maintained at 10nM and incubated with increasing concentrations of Ku70/80 (5–100 nM). Samples were resolved on 4–12% native TBE gels (Invitrogen) in 1× TBE buffer for 45 min at 120 V at 4°C. Cy5 fluorescence was visualised using a Typhoon fluorescence imager.

### Assembly of the SNHG32 asSL1 RNA–DNA-PK complex

For cryo-EM, Ku70/80, SNHG32 asSL1 RNA and DNA-PKcs were assembled in a final volume of 5 μL at concentrations of 12 μM Ku70/80, 48 μM asSL1 RNA and 6 μM DNA-PKcs. CHAPSO was added to a final concentration of 8 mM. Components were combined sequentially in cryo-EM buffer in the following order: Ku70/80, asSL1 RNA, DNA-PKcs and CHAPSO.

### Cryo-EM grid preparation

Three microlitres of assembled complex was applied to glow-discharged Quantifoil R1.2/1.3 Cu 300-mesh holey-carbon grids. Grids were glow discharged at 30 mA for 30 s before sample application. Vitrification was performed using a Vitrobot Mark IV (Thermo Fisher Scientific) operated at 4 °C and 100 % relative humidity. Grids were blotted for 3s at blot force 10 with no wait time and plunge-frozen in liquid ethane.

### Cryo-EM data collection

Cryo-EM datasets were collected at the Midlands Regional Cryo-EM Facility, University of Leicester, using a 300-kV Titan Krios transmission electron microscope equipped with a Gatan K3 direct electron detector. Grid quality and particle distribution were assessed by screening before data acquisition. Movies were acquired using EPU software (ThermoFisher Scientific).

Full acquisition parameters, including calibrated pixel size, total electron exposure, number of movie frames, defocus range, exposure time and number of acquired movies, are provided in **Table S1**.

### Cryo-EM image processing and model building

Movie frames were motion corrected and dose weighted, and contrast transfer function parameters estimated before particle picking and extraction. Particles were subjected to iterative two-dimensional classification, three-dimensional classification and refinement in cryoSPARC ^13^. Heterogeneous and non-uniform refinement strategies were used as appropriate to resolve distinct conformational states.

Final map resolution was assessed using the gold-standard Fourier shell correlation criterion at FSC = 0.143. The corresponding processing workflow is shown in **Figure S4**.

Atomic models of Ku70/80 and DNA-PKcs were initially fitted using previously determined structures as starting models (PDB: 1JEY ^14^ (Ku70/80) and PDB: 6ZHA ^10^ (DNA-PK). RNA was built manually into the corresponding density where supported by the map in Coot. Models were iteratively adjusted and refined against the cryo-EM density using Coot ^15^ and Phenix ^16^. Model geometry and map-to-model agreement were assessed using Phenix.

## Data Availability

All structural data presented are publicly available. Cryo-EM structures and maps are deposited at the PDB and EMDB.

## Acknowledgements and funding

We thank Dr Emma Hesketh, Dr Claudia Lancey and Dr TJ Ragan from the Midlands Regional Cryo-EM Facility at the Leicester Institute of Structural and Chemical Biology (LISCB) and major funding from MRC (MC_PC_17136) for help with grid preparation, screening, data collections and processing support. We thank the Lister Institute Prize and Medical Research Council for the standard research grant (MR/X00029X/1).

## Author contributions

A.J. Over-expressed and purified the proteins, collected, processed and analysed cryo-EM data and edited the paper. C.H. and H.A. Over-expressed and purified proteins. S.W.H. Cryo-EM data processing. J.S. Directed the study and edited the paper. K.M directed the study, performed functional experiments. A.K.C directed the study, wrote the paper and analysed cryo-EM data.

