## Supplementary Figures for "Structural Basis of *Alu* RNA Recognition by Ku70/80 and DNA-PK": SupplementaryInformation-Final.docx

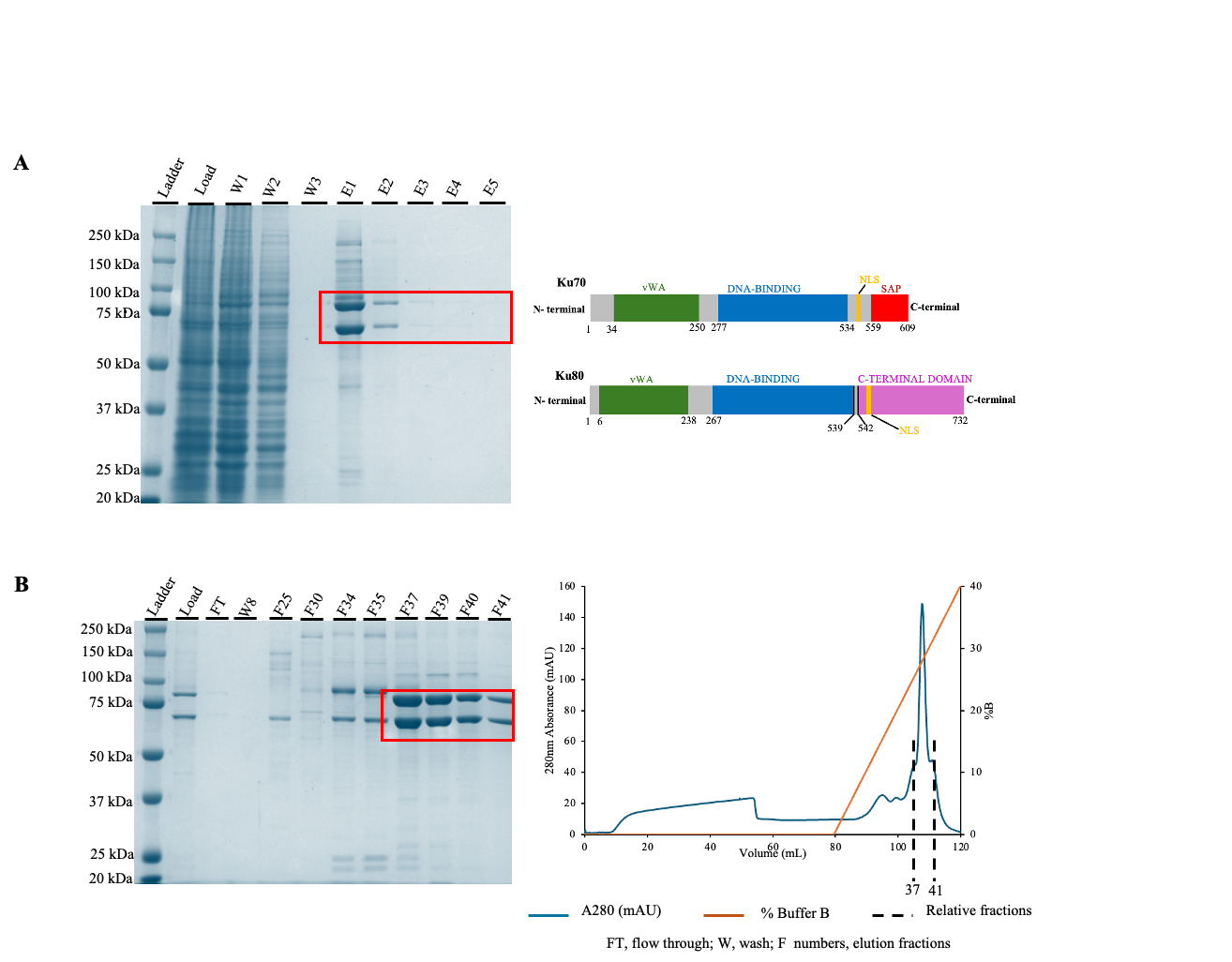

**Supplementary Figure 1**: **Purification of full-length Ku70/80**. **A)** SDS-PAGE gel of Ku70/80 Ni-NTA resin purification showing samples after-sonication (load), wash fractions (W1,2,3) and elution fraction (E1-5). Bands corresponding to molecular weight of Ku70 and Ku80 are represented by a red box, **B)** SDS-PAGE gel of Ku70/80 HiTrapQ HP column purification and corresponding chromatogram. Bands corresponding to molecular weight of Ku70 and Ku80 are represented by a red box.

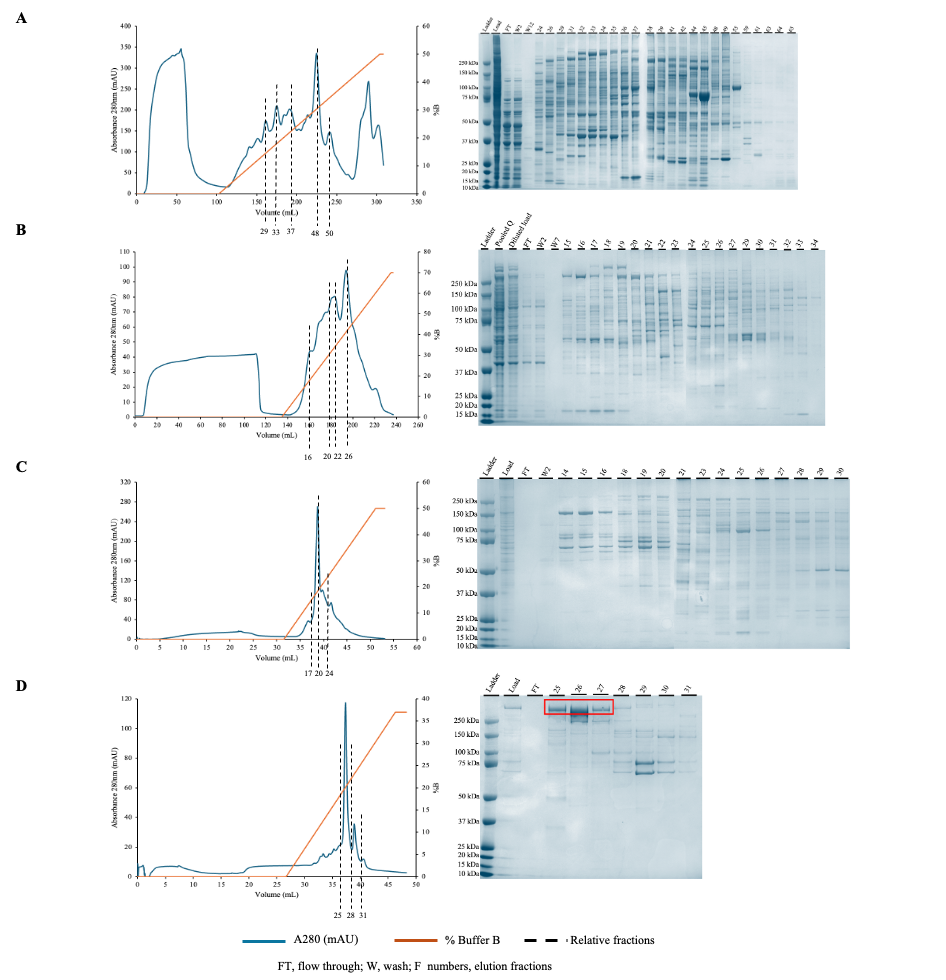

**Supplementary Figure 2: DNA-PKcs purification**. **A)** Q Sepharose anion-exchange AKTA chromatogram. Fractions containing DNA-PKcs were identified by SDS-PAGE gel analysis and pooled for downstream purification. **B)** Heparin affinity AKTA chromatogram of pooled Q Sepharose fractions. Peak fractions were analysed using SDS-PAGE gel. **C)** Mono-S cation exchange chromatography of pooled Heparin affinity fractions. SDS-PAGE gel was used to analyse peak fractions containing DNA-PKcs. **D)** Mono Q anion exchange chromatography was used as a final purification step. Peak fractions corresponding to DNA-PKcs were pooled (shown by red box).

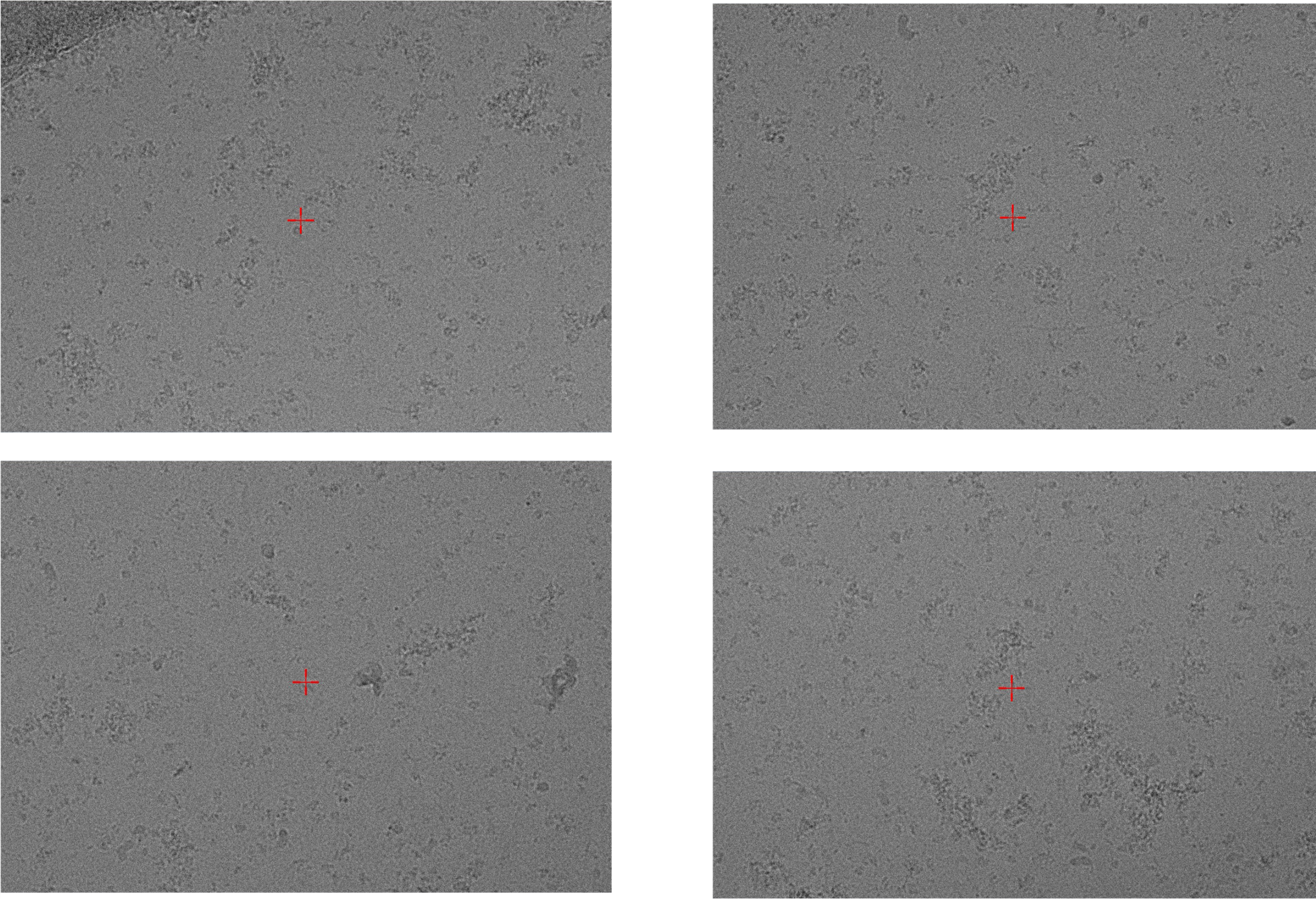

**Supplementary Figure 3: Example Cryo-EM micrographs of DNA-PK bound to SNHG32 asSL1 RNA.**

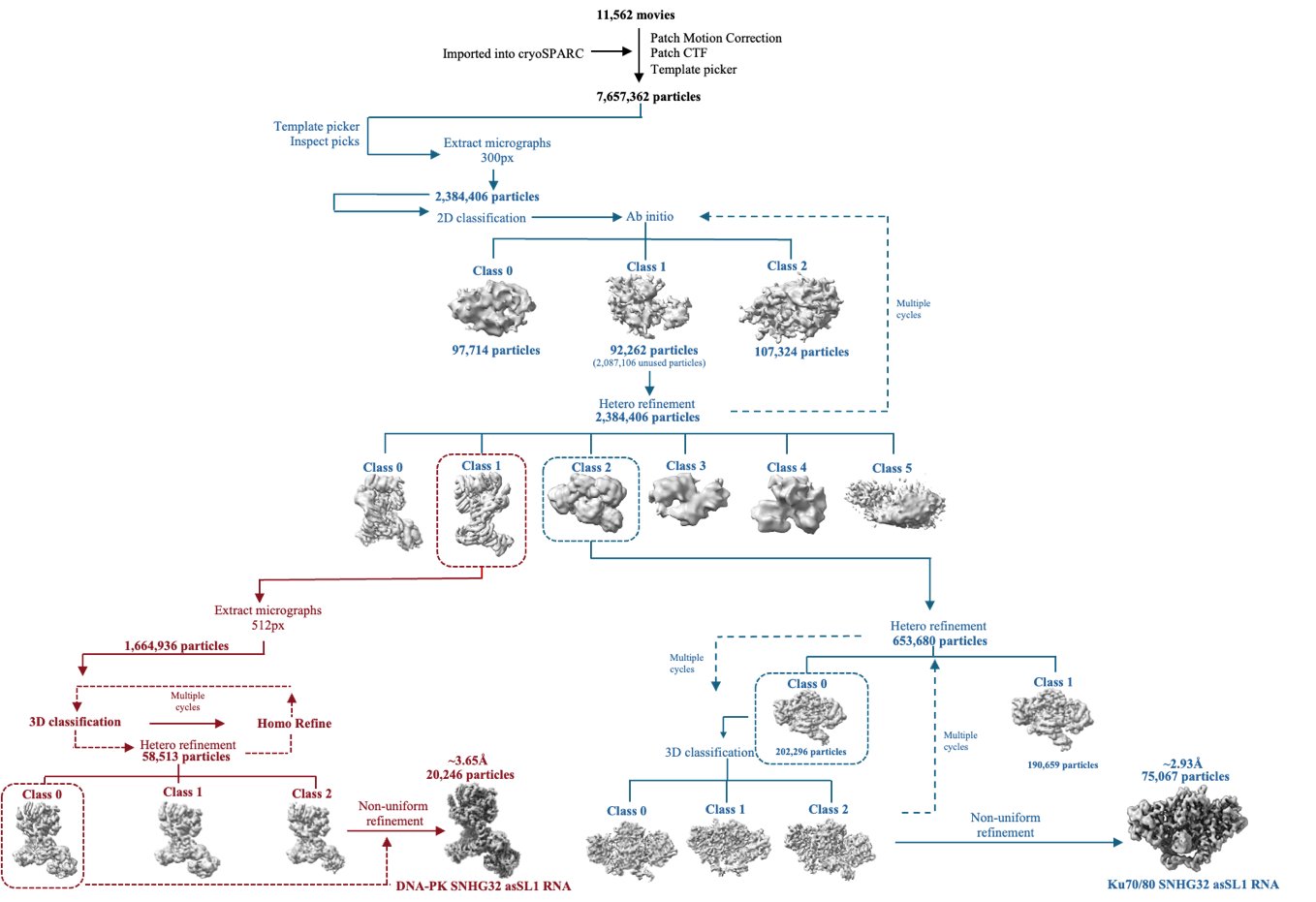

**Supplementary Figure 4: Single particle cryo-EM data processing workflows for Ku-RNA and DNAPK-RNA.** Movies were imported into CryoSPARC, followed by motion correction, CTF estimation and particle picking. Picked particles were subject to 2D classification and subsequent 3D models were generated using ab initio reconstruction. Heterogenous refinement was used to classify volumes representing Ku-RNA and DNAPK-RNA. The ‘best class’ for each representative dataset was then taken forward and processed as a separate dataset. For the DNAPK-RNA dataset, multiple rounds of 3D classification, heterogenous refinement and homogenous refinement were performed. For the Ku-RNA dataset, multiple rounds of heterogenous refinement and 3D classification was performed. A final non-uniform refinement map was produced with the final number of particles and resolution for an FSC of 0.143 is shown for both.

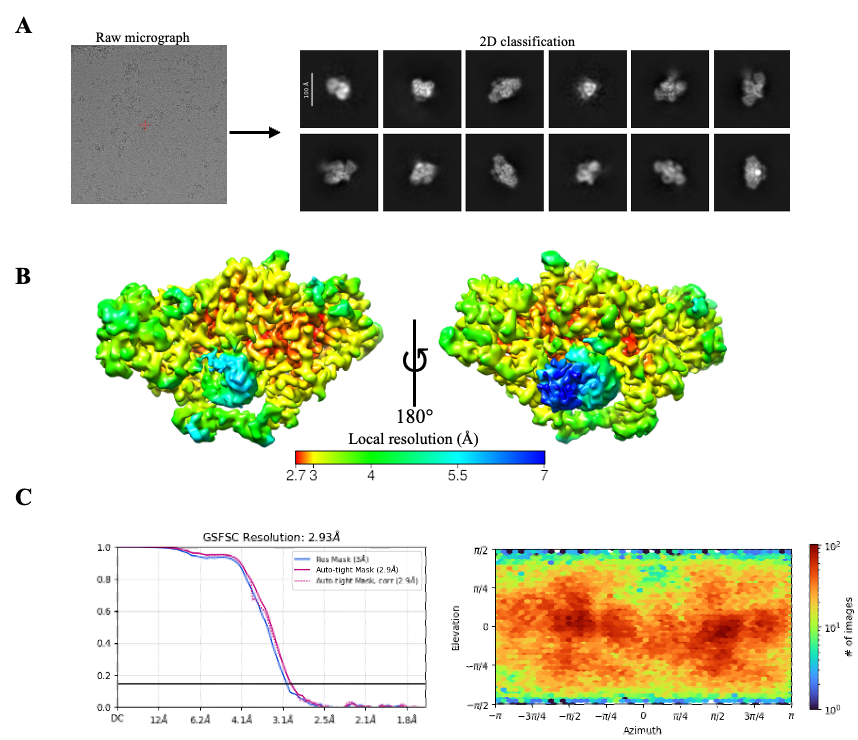

**Supplementary Figure 5: Cryo-EM data for Ku70/80 RNA data. A)** Raw micrograph and representative 2D classifications, **B)** Ku70/80 and RNA maps coloured by local resolution, scale below showing colours corresponding to resolutions, **C)** FSC resolution curve and viewing direction distribution shown as heat map.

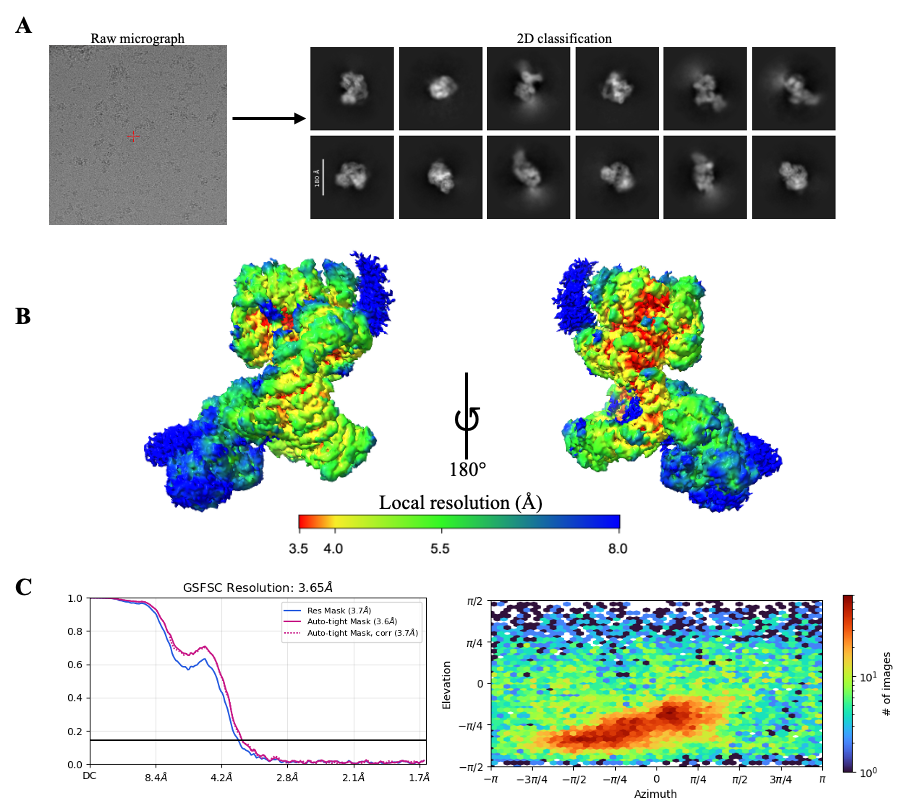

**Supplementary Figure 6: Cryo-EM data for DNA-PK RNA data. A)** Raw micrograph and representative 2D classifications, **B)** DNA-PK and RNA maps coloured by local resolution, scale below showing colours corresponding to resolutions, **C)** FSC resolution curve and viewing direction distribution shown as heat map.

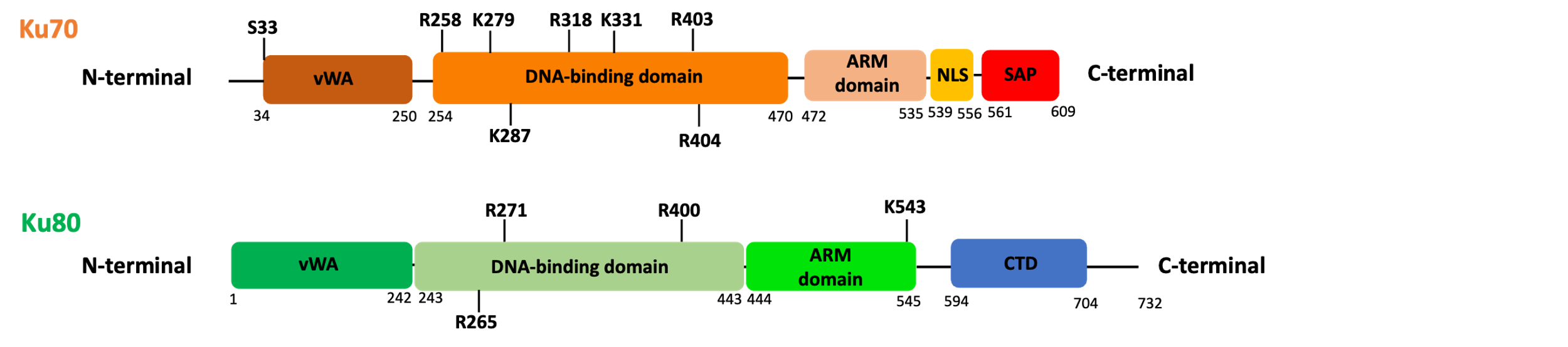

**Supplementary Figure 7: Domain organization of Ku70/80.** Ku70 shown in shades of orange and red and Ku80 in shades of green and the C-terminal region in blue. Residues from Ku70 and Ku80 interacting with the RNA are labelled.

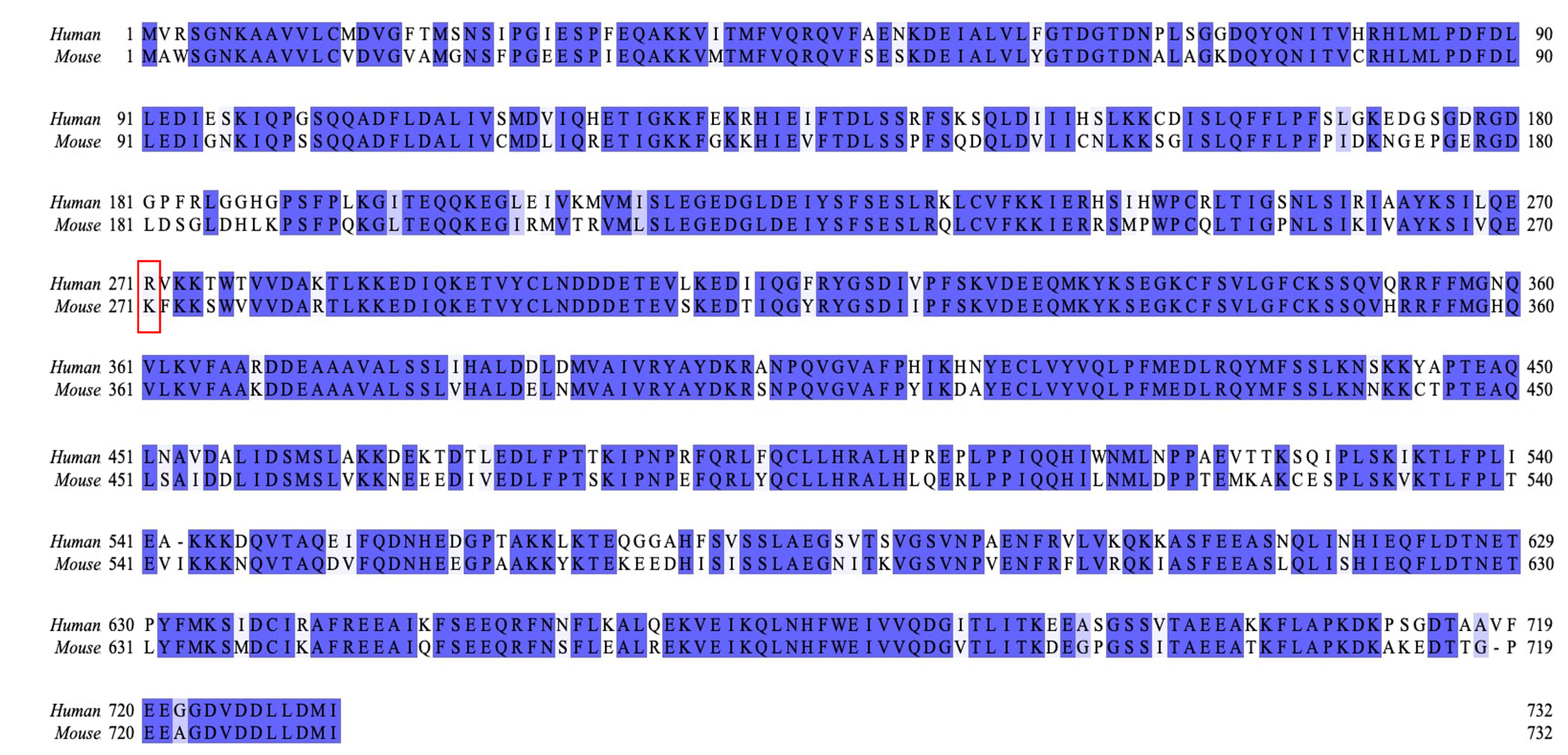

**Supplementary Figure 8: Multiple sequence alignment of Ku80 orthologs.** Protein sequence from *Homo sapiens* (human) and *Mus musculus* (mouse) was aligned using Clustal Omega, coloured by percentage identity. Key RNA interaction residue 271 identified with red box.

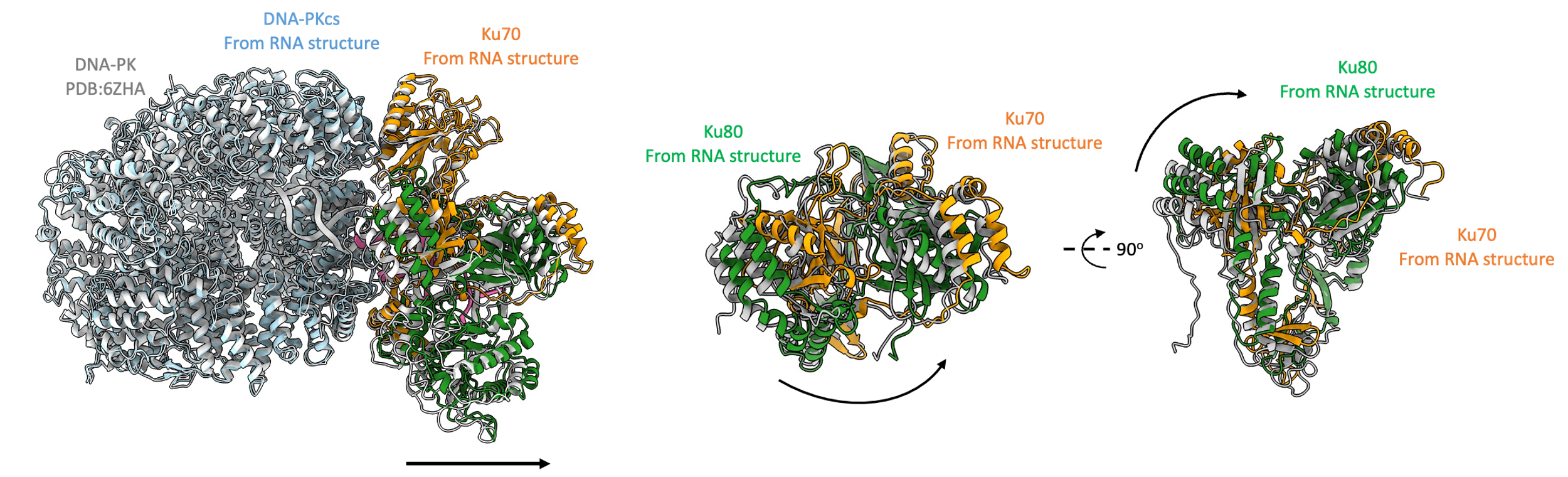

**Supplementary Figure 9: Movement of Ku70/80 relative to DNA-PKcs when bound to RNA compared to DNA.** DNA-PK with DNA (grey), DNA-PKcs with RNA (blue), Ku70-RNA (orange), Ku80-RNA (green).

**Supplementary Table 1: Cryo-EM data collection and data processing parameters.**

| **Data collection and processing** | **Ku70/80 and SNHG32 asSL1 RNA** | **DNA-PK and SNHG32 asSL1 RNA** |
| --- | --- | --- |
| Microscope | Titan Krios | Titan Krios |
| Detector | Gatan K3 | Gatan K3 |
| Magnification (kV) | 105 | 105 |
| Energy filter slit width (eV) | 20 | 20 |
| Voltage (kV) | 300 | 300 |
| Flux on the detector (e-/pix/sec) | 17.5 | 17.5 |
| Electron exposure on sample (e/Å^2^) | 50.19 | 50.19 |
| Defocus range (µm) | -2 to -0.8 | -2 to -0.8 |
| Calibrated pixel size (Å) | 0.824 | 0.824 |
| Symmetry imposed | C1 | C1 |
| Extraction box size (pixels) | 300 | 512 |
| Final particle images (no.) | 75,067 | 20,246 |
| Map resolution at FSC= 0.143 (Å) | 2.93 | 3.65 |
